# Opportunities to reduce extinction risk across land, sea and inland waters

**DOI:** 10.64898/2026.12.23.769869

**Authors:** Francesca A. Ridley, Benjamin R. Goldstein, Leon Bennun, Thomas Brooks, Stuart H. M. Butchart, Michael Winston Dales, Frank Hawkins, Randall R. Jimenez, Nicholas B.W. Macfarlane, Philip JK McGowan, Thomas Starnes, Simon Tarr, Joe Turner, Daniele Baisero, Monika Bohm, Matilda J. M. Brown, Florence Curet, Nicholas K Dulvy, Eresha Fernando, Etienne Fluet-Chouinard, Rikki Gumbs, Ryan Hills, Craig Hilton-Taylor, Mike Hoffmann, Mark Leckie, Sebastian Pipins, Malin Rivers, Andrés Rodriguez, Oladimeji Salako, Catherine Sayer, Martin Sneary, Bernardo Strassburg, Arnout Van-soesbergen, Thomas A. Worthington, Louise Mair

## Abstract

Biodiversity across land, sea and inland waters is fundamentally interconnected (Purvis & Hector, 2000), yet is often measured and managed in isolation. This extends to metrics that are increasingly used by governments, civil society, and businesses to track their contributions to global goals and targets. We produce the first global estimates of opportunity for threat abatement to reduce species extinction risk integrated across all three realms, encompassing 29,083 species (13,485 plants, 9,391 tetrapods, 4,739 fishes and 1,468 invertebrates), using a novel cross-realm habitat mapping method and the Species Threat Abatement and Restoration (STAR) metric. Globally, 95% of the opportunity is located in terrestrial or inland water habitats, with almost 50% concentrated in ten countries. The greatest opportunities lie in abating the impact of non-timber crops (21.7%) and logging (14%), largely driven by threats to tetrapods and trees. In inland water and marine realms, pollution and fishing held the greatest opportunity (25.2 and 41.2%), respectively. Our results reveal that i) most threats transcend realms, ii) species-threat combinations vary geographically, and iii) both targeted action in high-opportunity areas and coordinated action across realms and landscapes are required to meaningfully reduce extinction risk. Such understanding is crucial to galvanise whole-of-government and whole-of-society effort for reducing biodiversity loss.

## Main text

Reversing biodiversity loss remains one of the most important and intractable global challenges (CBD, 2026; IPBES, 2019). Species continue to be lost or pushed closer to extinction, despite commitments to halt human-induced extinctions (Butchart et al., 2025, 2010). Identifying appropriate solutions is challenging due to the multifaceted nature of biodiversity, which makes it difficult to measure (Purvis & Hector, 2000) and promotes separate, isolated fields of study for different facets. One example is the tendency to study the terrestrial, marine and inland water realms in isolation, despite their fundamental interconnections (Tulloch et al., 2021). A total of 17,551 species on the IUCN Red List (9.7%; version 2026-2) rely on multiple realms (land, sea or inland waters) to feed, reproduce, or complete seasonal cycles (Beger et al., 2010). Moreover, threats from a single source frequently impact species across realms (Álvarez-Romero et al., 2015). Realms also receive unequal levels of conservation effort, with marine and inland waters receiving less research and conservation attention than the terrestrial realm (Di Marco et al., 2017), despite often being at greater risk (Dulvy et al., 2014; Sayer et al., 2025). In recognition of the scale of the biodiversity crisis, the Kunming-Montreal Global Biodiversity Framework (KMGBF), adopted through the Convention on Biological Diversity, emphasises the need for action across land, sea and inland waters (CBD, 2022a). Although there is now greater consensus on how to measure the state of biodiversity (CBD, 2022b; NPI, 2026), comparable measurement across realm boundaries remains a challenge. To acheive global goals, we urgently need methods of measuring progress towards global targets that transcend realm boundaries. Here, we present the first global estimate across land, sea and inland waters of opportunities to reduce extinction risk by addressing species’ threats.

To do this, we used the threat abatement component of the Species Threat Abatement and Restoration metric (STAR_T_), which quantifies the potential reduction in species extinction risk achievable through actions to reduce and mitigate (collectively abate) threatening human activities within species’ currently available habitat (Mair et al., 2021). The STAR metric was designed as a bottom-up scalable tool for measuring contributions towards Goal A of the KMGBF, particularly to halt species extinctions and reduce extinction risk. STAR_T_ assumes that if all threats to a threatened or Near Threatened species were abated - and abatement sustained - the species would recover sufficiently to qualify for down-listing to Least Concern. Previous realm-specific estimates of STAR_T_ (Mair et al., 2021; Ridley et al., 2026; Turner et al., 2024) weighted the opportunity in specific locations by each species’ total realm-specific habitat. However, if threats were entirely abated in one realm (e.g. terrestrial) but left unabated in another (e.g. marine), it is unlikely that a species occurring across multiple realms could recover sufficiently. STAR_T_ underpins IUCN’s approach for Rapid High Integrity Nature-positive Outcome (RHINO) that supports a growing number of sectors to understand their interface with nature, set science-based targets and measure progress (IUCN, 2025a) and is a recommended measure of extinction risk in the Nature Positive Initiative’s state of nature metrics framework (NPI, 2026). Adaptations to estimate STAR_T_ for the marine realm (Turner et al., 2024) and data-driven methods to map available habitat in inland waters (Ridley et al., 2025) laid the crucial foundation for integrating global STAR_T_ estimates across realms, but these advances had not been combined due to inconsistencies in methods and underlying data. We overcame this challenge by developing a novel approach to map species’ area of habitat (AOH; defined by Brooks et al. (2019) as suitable habitat at suitable depth or elevation within a species’ range) across realms. We then applied it, in combination with new terrestrial AOH maps for trees (Salako et al., 2026), to estimate STAR_T_ across 29,083 species.

We calculated STAR_T_ scores across realms for Near Threatened (NT) and threatened (Vulnerable (VU), Endangered (EN) or Critically Endangered (CR) species. Our global estimates are the first to bring together comparable numbers of animals (n=15,598) and plants (n=13,485), including 9,391 tetrapods (3,309 amphibians, 2,134 birds, 1,723 mammals and 2,225 reptiles), 4,739 fishes, 1,468 invertebrates (705 freshwater dragonflies and damselflies, 479 freshwater crabs, crayfish and shrimp, 282 reef-forming corals, 1 lobster and 1 cephalopod), 13,454 trees (excluding mangroves) and 31 mangroves and seagrasses. The global total opportunity (STAR_T_) of 7,222,800 STAR units is derived by summing the estimated STAR_T_ score per species, which is determined by the species’ extinction risk category (NT = 100, VU = 200, EN = 300, and CR = 400). Each species’ total STAR_T_ score is assumed to be evenly distributed across their AOH (Mair et al. 2021), allowing spatially explicit estimates of threat abatement potential (Figure 1).

**Figure 1.**
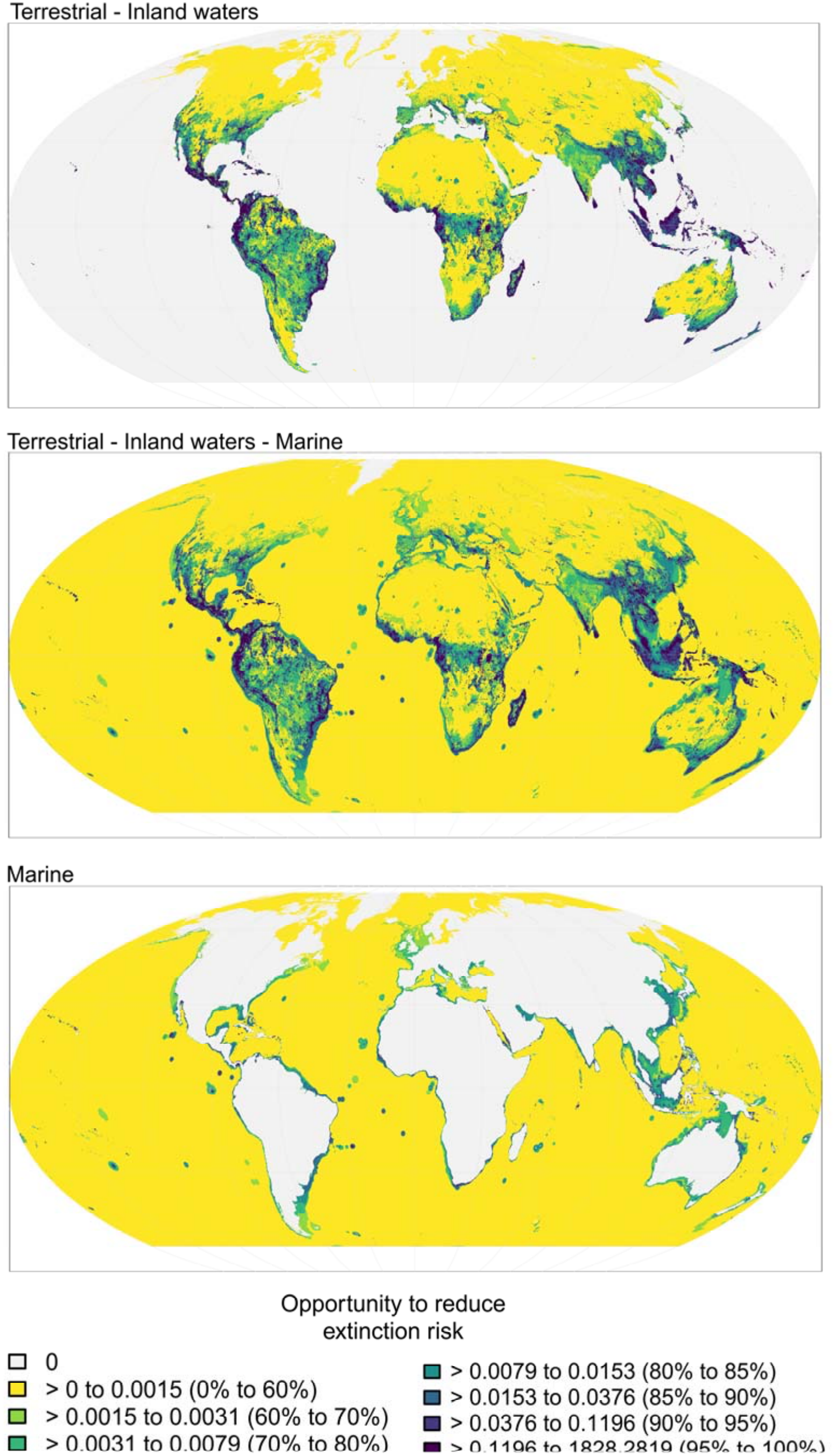
The geographic distribution of total STAR_T_ scores across comprehensively assessed animals and plants per 1 x 1 km cell (Mollweide Equal Area Projection system). The top panel shows STAR_T_ from terrestrial and inland waters, the bottom shows STAR_T_ from the marine realm and the central panel shows their union. Cells are coloured by the percentiles of all non-zero cells in the unified data and labels are the value (and percentiles) associated with each level.

### Global opportunity to reduce extinction risk among species groups and realms

Across all species, we estimated that 95% of the total opportunity to reduce global extinction risk occurs inland (i.e for terrestrial and inland water habitats collectively) and 5% occurs in marine habitats. Among cross-realm species, however, the relative opportunity of marine habitats was much higher, being 99.5% of the total opportunity for Terrestrial-Marine species, 91.3% for Marine-Inland water species, and 21.2% for species associated with all three realms.

Among the groups of species included and realms, opportunity was roughly proportional to the number of species (Figure 2). Trees contributed the most to the total global opportunity through having the largest number of species (47.4% of the total estimated STAR_T_ score and 46.3% of included species). Across remaining groups, the difference between the group’s percentage of total STAR_T_ and its percentage of species ranged from −1.6 (for birds) to 1.2 (for amphibians), where a negative difference indicates a percentage of species higher than percentage of STAR_T_.

**Figure 2.**
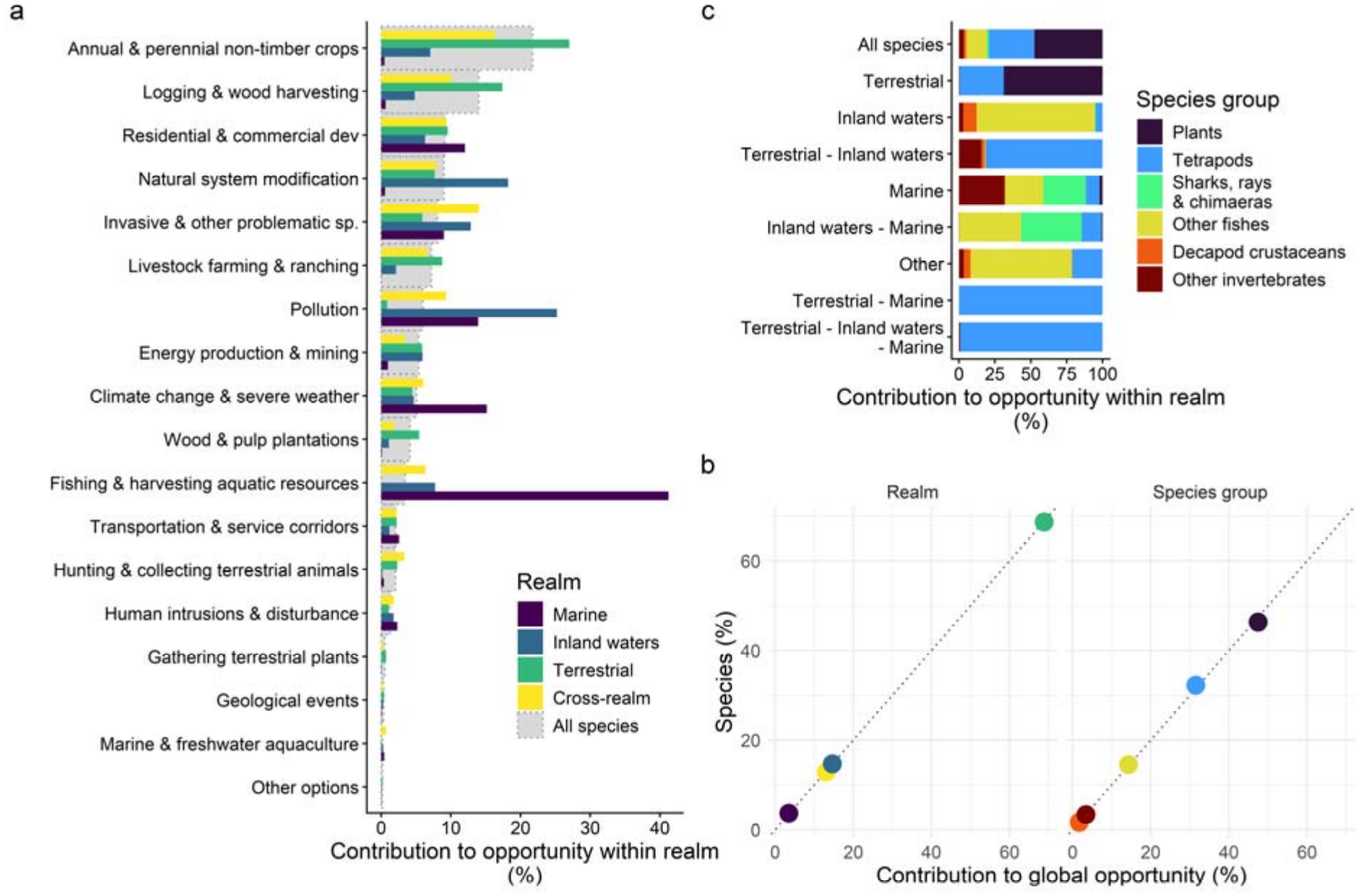
Opportunity to reduce extinction risk (STAR_T_) among threats, realms and species’ groups. Panels represent a) percent contribution of threats to total STAR_T_ within realms and overall (all species), b) relative contribution of species groups within each realm and overall and c) percent contribution to total STAR_T_ relative to percent contribution to total species for each realm and species’ group. For visualisation, threats were grouped at level 1 in the IUCN-CMP threat classification scheme v3.3 (IUCN-CMP, 2022) apart from agriculture & aquaculture and biological resource use that are presented at level 2, following (Mair et al., 2021).

Exclusively terrestrial species made up the greatest share of global STAR_T_ (68.8% of STAR_T_ among 19,977 species [68.7%]), followed by exclusively inland water species (14.6% of STAR_T_ among 4,284 species [14.7%]) and exclusively marine species (3.5% of STAR_T_ among 1,071 species [3.7%]) (Figure 2). A total of 12.1% of the global STAR_T_ came from the 12.1% of species that occur across multiple realms.

The opportunity to reduce extinction risk varied geographically and was highest in tropical and sub-tropical coastal regions. Global species’ extinction risk could almost be halved (potential reduction of 48%) if all threats were completely abated across the 10 countries with the highest total STAR_T_ score within their terrestrial and Exclusive Economic Zone (EEZ) boundaries (Madagascar, Brazil, Indonesia, Mexico, Colombia, China, Papua New Guinea, Ecuador, Australia, India; Supplementary Table S2). These findings broadly align with terrestrial tetrapod approaches (Mair et al., 2021; Ridley et al., 2026), noting that the global estimate was primarily driven by terrestrial species. One difference here is the presence of Papua New Guinea, where 36% of the endemic tree species are threatened (Barstow, Jimbo, & Davies, 2023), among the highest-opportunity countries or territories (hereafter ‘countries’).

The relative contributions of marine versus inland areas varied across the highest-opportunity countries. Madagascar and Indonesia each represented almost 10% of the total inland and marine opportunities respectively, yet Madagascar was 23rd highest in marine opportunity (0.9%), while Indonesia was third highest in inland opportunity (5.7%). Brazil (representing 8.5% of inland opportunity and 4.6% of marine opportunity), and Mexico (representing 5.5% of inland opportunity and 4.5% of marine opportunity) were among the four highest opportunity countries within both inland and marine areas. Australia held 8.7% of the marine opportunity compared with 2.6% of the inland opportunity (Table S3).

When opportunity was assessed relative to country size, Singapore showed the greatest conservation opportunity per km^2^ (estimated STAR_T_ score of 809 across a collective inland and marine area of 1,372 km^2^). Located within the Sundaland biodiversity hotspot (Mittermeier et al., 2004), Singapore has overall high biodiversity relative to its size (Ng et al., 2011), and multiple endemic species of a range of groups. The Pitcairn Islands contained the highest density of opportunity in inland areas (inland STAR_T_ score = 1,828 across 54.2 km^2^) and Jordan contained the highest density of opportunity in marine areas (marine STAR_T_ score = 6 across 97 km^2^); Supplementary Table S2). The Pitcairn islands are highly geographically isolated, resulting in high concentrations of terrestrial endemic and range-restricted species (Kingston & Waldren, 2005). Conversely, Jordan’s tiny marine area covers part of the biodiversity-rich Gulf of Aqaba (Al-Rshaidat et al., 2016).

### Opportunities from addressing different threats and geographic threat combinations

Among realms, around half the total opportunity to reduce extinction risk could be achieved by abating the impact of two to four threats, but the specific threats with the greatest opportunity differed. Addressing non-timber crops held the greatest opportunity for terrestrial-exclusive species (27%), followed by logging (17.4%), which heavily influenced the share of overall global opportunity from addressing these threats (21.7% and 14% global STAR_T_ respectively). Residential & commercial development and invasive species/diseases (including problematic native species) made relatively high contributions across most realms, resulting in a high share of overall global opportunity (9.1% and % of global STAR_T_, ranking 3rd and 5th). The high opportunity from abating natural system modification (e.g. dams and wetland draining) in inland waters resulted in this threat ranking fourth overall (9% of global STAR_T_). Threats’ share of total opportunity in inland waters and marine realms deviated from the share overall, with unsustainable fishing contributing 41.2% of the total potential to reduce extinction risk in the marine realm, followed by climate change (15.2% of opportunity for marine-exclusives). Pollution was the greatest threat to species exclusively associated with inland waters (25.2%), while also making non-trivial contributions for marine-exclusive and cross-realm species (13.9% and 9.3% respectively). However, the importance of fishing, climate change and pollution to aquatic species is less well reflected in their share of overall global opportunity (3.4, 5.1 and 6 % respectively) due to lower numbers of aquatic species compared with terrestrial-exclusive species.

A principal components analysis of patterns in co-variance between threats revealed spatial structure in threat combinations. The first principal component (PC1), which explained 36.6% of variance in the percent share of opportunity across space, showed a split between locations occupied by species most impacted by fishing and invasive species and locations with species most impacted by non-timber crops, hunting, and logging. This split largely corresponded to differences in threat combinations between marine and inland systems (Figure 3). The second principal component (PC2), explaining 31.6% of variance, largely reflected a dichotomy between threats from fishing and from invasive species, seemingly most relevant for places not impacted by non-timber crops, hunting, and logging (since these threats’ loadings were orthogonal to PC2). While these threat complexes largely correspond to a marine/inland split, there was also heterogeneity within realms - evidenced by low levels of PC1 in many parts of North America and Australia, and relatively high levels of PC1 in northern hemisphere seas - illustrating the value of cross-realm syntheses of conservation opportunity. For example, the prevalence of invasive species in marine systems may in some cases be contributed by seabirds, whose ranges stretch across marine habitats but who may be threatened by invasives in small portions of their range (e.g. breeding sites), which highlights the need for cross-realm coordination to abate threats. A further 31.8% of variation was not explained by the first two principal components, consistent with a great deal of heterogeneity among locations, beyond the threat combinations captured by PC1 and PC2. Terrestrial systems in particular show a high degree of diversity in threats, reflected by the fact that co-occurring threats from agriculture, hunting, and logging typically account for a relatively modest fraction of total threat abatement potential even in areas where they dominate (Figure 3c).

**Figure 3.**
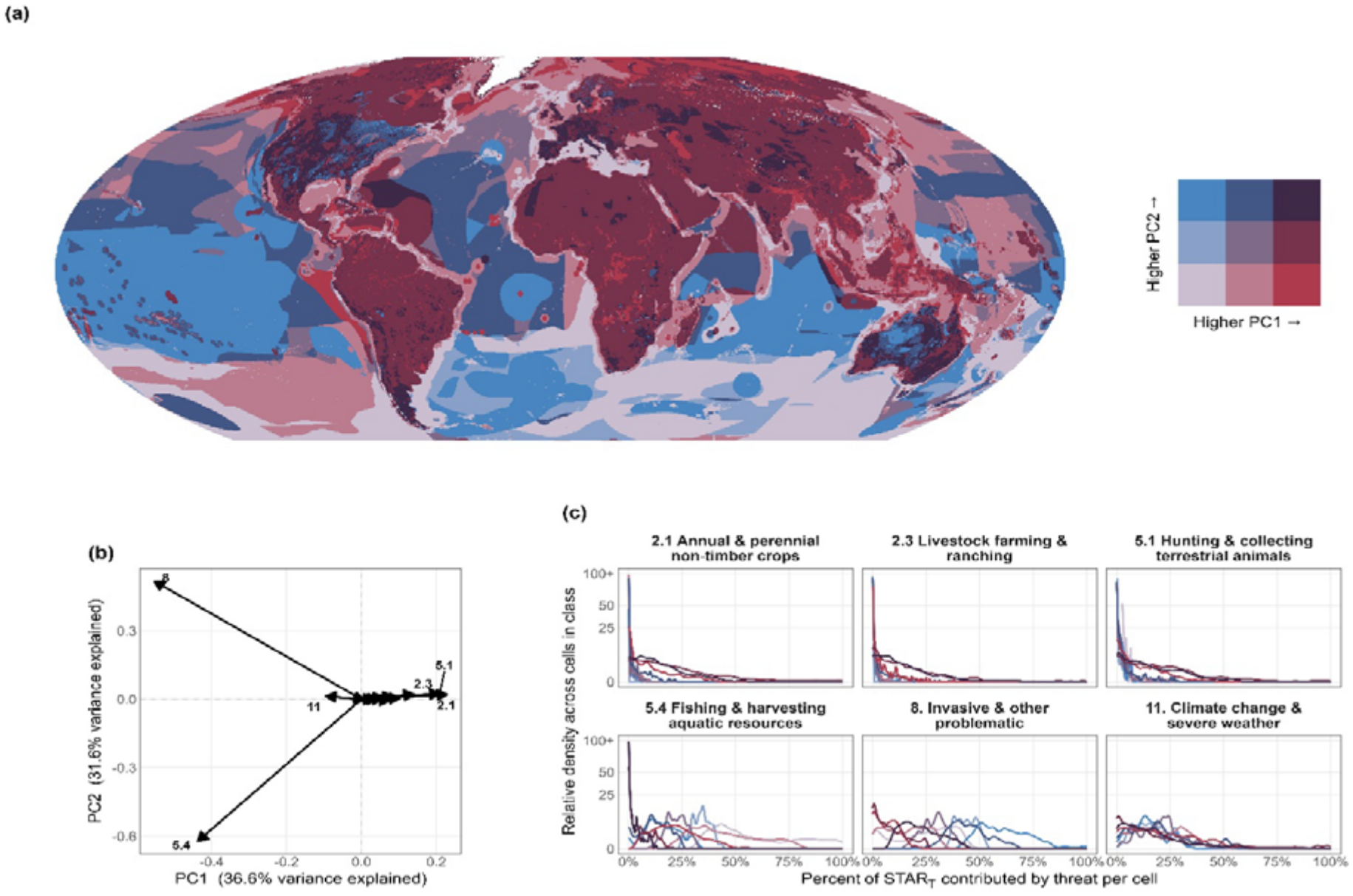
Geographic distribution of threat combinations, a) The geographic distribution of threat principal components (PC1 and PC2) per 1 x 1 km cell in Mollweide Equal Area Projection system. Percentages in the legend show the percentage of cells in each class. b) The loadings of each threat relative to PC1 and PC2. c) The distributions of threat prevalence across cells in each class, included to illustrate the association between colours and levels of relevant threats.

Global estimates of conservation opportunity can be used to identify, at the national level, which threat reduction targets (Targets 1-8) within the KMBGF are most critical for contributing to global species extinction risk reduction (Goal A), and which sectors need to be engaged. We demonstrate this application of STAR_T_ with examples from Italy, Madagascar and Sri Lanka (Figure 4), which represent different geographic contexts, yet are all within biodiversity hotspots (Myers, 2000).

**Figure 4.**
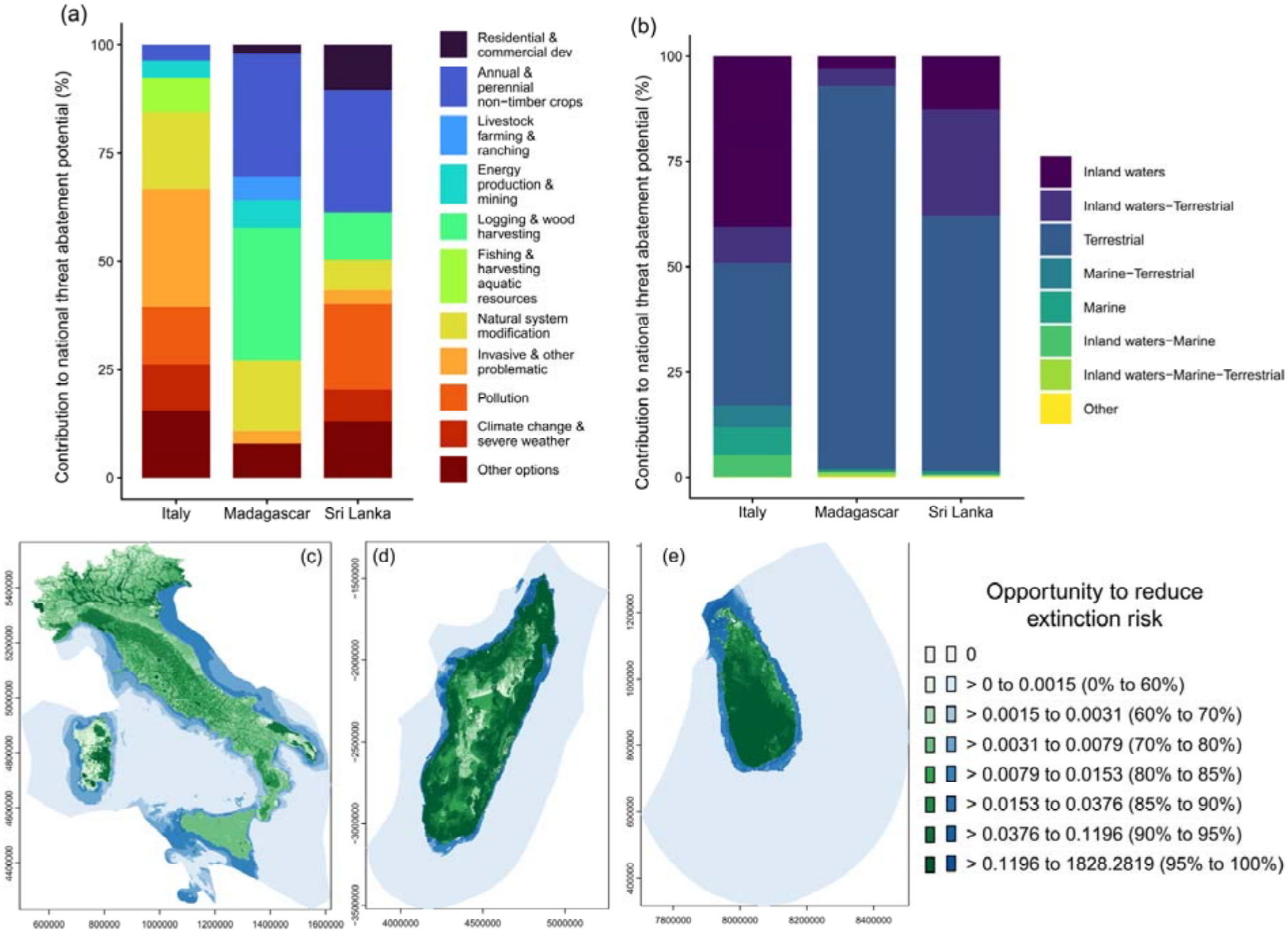
Opportunity to reduce extinction risk by abating threats for animals and plants in three example countries a) relative contributions of the 7 highest ranked threats (threats outside the top 7 are grouped with threat 12 ‘Other options’), b) share of national total STAR_T_ by realm, and c - e) STAR_T_ per 1 x 1 km cell (Mollweide Equal Area projection system) for c) Italy, d) Madagascar and e) Sri Lanka. In b), ‘Other’ indicates species that were only associated with habitats not translated to land or sea cover classes and where the whole range was considered potentially suitable habitat. In c - e) STAR_T_ values across inland (terrestrial and inland-waters) are shades of green and STAR_T_ in marine areas are shades of blue. Cells are coloured by the percentiles of all non-zero cells in the unified data (inland plus marine) and labels are the value (and percentiles) associated with each level.

The total STAR_T_ score for Italy represents 15,125 (0.2% of the global total), with 90.6% of its total potential in inland areas. Inland water-exclusive species contributed more opportunity than terrestrial-exclusive species (40.5% and 33.8%, respectively). The largest single opportunity for Italy lay in tackling invasive and other problematic species (27.3%), highlighting the importance of Target 6 within the KMGBF for achieving species extinction risk reduction (Goal A). There were 90 named alien invasive species contributing to the total STAR_T_ score for Italy. This data can inform proactive or reactive interventions depending on whether the invasive is already present or represents a potential future threat (Canessa, Costa, Rosa, & Salvidio, 2024). Further opportunity came from natural system modification (17.6%), fishing and harvesting aquatic resources (8.1%) and climate and severe weather (10.8%), which have interacting effects. Impact from water abstraction is exacerbated by increasingly frequent droughts under climate change (Cramer et al., 2018), and all marine species are of greater risk from climate change in seas like the Mediterranean, where migration to cooler waters is restricted (Ben Rais Lasram et al., 2010).

The total STAR_T_ score for Madagascar was 665,950 (9.2% of the global total), with 99.5% of its total potential in inland areas. Terrestrial-exclusive species made up 91% of the total potential of Madagascar, with the remainder mainly contributed by inland water-exclusive or inland water-terrestrial species (collectively 7%). Over half (59.2%) the total potential in Madagascar could be achieved through action to abate the impact of non-timber crops and logging. These results reflect Madagascar’s exceptionally high levels of endemic forest biodiversity (Goodman, 2023), which has undergone extensive habitat loss and fragmentation due to forest clearance for shifting agriculture (Vieilledent et al., 2018; Ralimanana et al., 2022), and point to action under KMGBF Target 10 (sustainability in agriculture and forestry) as a major contributor to reducing species extinction risk.

The total STAR_T_ score for Sri Lanka was 131,784 (1.8% of the global total). Terrestrial-exclusive species made up 60.6% of the total potential of Sri Lanka, with the remainder mainly contributed by inland water-exclusive (12.6%) or inland water-terrestrial species (25.2%). Logging, non-timber crops, and pollution were the top threats in Sri Lanka, with similar relative contributions (30.6%, 28.6%, and 19.8%, respectively). Unlike many tropical countries, where biodiversity loss is driven by frontier deforestation, Sri Lanka has a long history of monoculture plantation agriculture, which contributes to agrochemical runoff (Suraweera et al., 2023). Action towards KMGBF Target 10 is therefore crucial in Sri Lanka, with a need to consider how biodiversity disclosures (Target 15) and positive biodiversity incentives (Target 18) could be effectively implemented in an agricultural industry that exports to an international market (Irwin & Geschke, 2023).

### Importance of realm-integrated approaches

Our analysis shows that global understanding of conservation opportunity is distorted when considering realms in isolation. We included 3,518 cross-realm species (12% of all species included), providing the first comprehensive AOH global mapping and inclusion of these species in STAR_T_ estimates. For certain cross-realm groups (Terrestrial-Marine and Marine-Inland water), we found that if opportunities to abate threats were only considered among inland habitat, threats would be left unabated in up to 99.5% of their globally available habitat. Multi-realm species may use different realms for different parts of their life cycle, making multiple realms indispensable to their survival (e.g. seabirds and diadromous fishes). Integration across realms is therefore crucial for these species to be effectively considered in global conservation metrics.

The dominant threats varied among realms, with agriculture dominating in terrestrial habitats, fishing in marine and pollution in freshwater. Each realm therefore requires context-specific conservation strategies, but our results highlight that realms should not be treated in isolation - not just for multi-realm species - but also because no threat was isolated to any one realm. Indeed, threats can have pervasive effects across realms, for example agriculture can drive forest clearance that not only impacts terrestrial species but can also lead to pollution through runoff that travels through freshwater habitats to the marine environment (Mallin & Cahoon, 2003; Moss, 2008).

Estimated STAR_T_ provides an indication of where, and among which threats, the greatest opportunities to reduce species extinction risk can be found. Given the interconnectedness of realms, however, and the diffuse nature of many threats, coordinated strategic action across multiple threats, places and realms can be as efficient in reducing species extinction risk compared to focused action on the few threats, places and realms with the greatest estimated potential.

### Ongoing challenges to represent nature comprehensively

To apply a global approach across many diverse taxa, certain assumptions must be made. Here, the major assumptions are that species’ populations and threats are evenly distributed throughout the species’ AOH. Site-level calibration of estimated STAR_T_ overcomes these assumptions by confirming which species are present and the relative impact of threats to those species at site level (Mair et al., 2026; Mair et al., 2026). A further source of uncertainty in estimated STAR_T_ relevant to realm integration is the unequal impacts of threats across many migratory species’ breeding and non-breeding habitat. Other metrics make some effort to include this (e.g. LIFE; Eyres et al. 2025), which could inform development of STAR, however LIFE is so far limited to terrestrial vertebrates and is not reliant on additivity across locations in the same way that STAR is and the challenge of developing an approach that is applicable across realms and to highly diverse migratory species groups has yet to be met. Species’ ecology is beautifully complex and we will never be able to perfectly represent ecological dynamics in global estimates. However, this unified approach represents a major step towards future incorporation of migration behaviour (particularly inter-realm) and the differing importance of seasonal habitat (e.g. breeding versus non-breeding). Such advances would enable conservation opportunities to be evaluated according to the ecological significance of habitats, including breeding, non-breeding and migratory areas, rather than their spatial extent alone. By integrating terrestrial, inland water and marine realms, our approach establishes a basis for more ecologically informed, spatially explicit assessments of opportunities to reduce species extinction risk.

Representing nature comprehensively represents an ongoing challenge. Some spatial bias from input data availability is overcome by restricting to comprehensively assessed taxa, a choice intended to minimize the extent to which certain places or threats are underrepresented due to data availability, but this is an imperfect solution. For both cephalopods and lobsters nearly all species were either Data Deficient or Least Concern (98.9% of 753 cephalopods and 99.2% of 247 lobsters; Red List version 2025-2), so once refinements by extinction risk category, relevant threats and spatial data availability were applied, a single species of each group remained. Therefore, although the two remaining species represent opportunities to reduce extinction risk, our overall results may not be representative of these groups. More widely, some or many Data Deficient species may prove to be threatened or Near Threatened and therefore represent opportunities to reduce extinction risk, but this cannot be quantified until sufficient data on these species enable their Red List status to be reassessed. Approaches to estimate extinction risk for Data Deficient species suggest that they are at higher risk in some groups (Bland, Collen, Orme, & Bielby, 2015; Borgelt, Dorber, Høiberg, & Verones, 2022) but not others (Butchart & Bird, 2010).

Our analyses also do not represent mainland Antarctica and some surrounding islands, due to the limited extent of the land cover data used. Antarctica supports highly specialised biodiversity and important breeding and feeding habitat for many wide-ranging species (A. J. Constable et al., 2023; Maturana, Spencer, Orlando, Convey, & Contador, 2025). Despite relatively limited direct human disturbance, Antarctic species face increasing threats from climate change, invasive species and fisheries (A. J. Constable et al., 2023; Lee et al., 2022). Approximately 65% of native taxa are projected to decline by 2100 (Lee et al., 2022). Although our unified framework can accommodate alternative geospatial inputs, improved spatial datasets and harmonised approaches are needed to integrate Antarctic habitats into global assessments of conservation opportunities.

### Realm-integrated metrics to whole-of-society action

Since the original global estimates (Mair et al., 2021), STAR_T_ has expanded to become a flexible tool supporting opportunity and risk screening, site-level calibration, target setting and monitoring progress of threat abatement activities (Mair et al., 2026a; 2026b) under IUCN’s RHINO approach (Rapid High Integrity Nature-positive Outcomes; IUCN, 2025a). This approach is being piloted by businesses in a variety of locations (www.iucnrhino.org/case-studies), with implementation guidance for governments and civil society (IUCN, 2025d, 2025e), translated into national priorities (Mair et al., 2023), and used to assess impacts of supply-chain linked products (Irwin & Geschke, 2023; Irwin, Geschke, & Mackenbach, 2024).

Bringing these three realms together is critical for reporting against global biodiversity goals and targets. *The State of Biodiversity Action* report (CBD, 2026), published at Convention on Biological Diverstiy’s 17th conference of the Parties concluded that implementation was insufficient to meet the KMGBF’s 2030 targets, and drew attention, inter alia, to “marine, coastal and inland water ecosystems consistently showing gaps in coverage”. It also stated that implementation of the Framework’s Considerations (see Section C of CBD 2022b), which includes ‘Whole-of-government and whole-of-society approach’, ‘Science and innovation’ and ‘Collective effort towards the targets’. A key message emerging from CoP17, therefore, was that it is not ambition that is lacking, but implementation of existing commitments. The STAR approach and its underlying data provide a mechanism for more rigorous analysis of what is needed to address gaps in marine and inland water coverage, and provides the means for all actors in society to work in a consistent, and measurable, way towards the 2050 goals.

Corporate contributions to the KMGBF are emerging as a significant component, facilitated by agreement on the Nature Positive Initiative (NPI) state-of-nature indicators and metrics (NPI, 2026) and their uptake into corporate disclosure and target-setting frameworks. In October 2026, the Taskforce on Nature-related Financial Disclosure (TNFD), the Science Based Targets Network (SBTN) and NPI released a coordinated package of guidance, with the NPI metrics integrated into both TNFD’s LEAP v2.0 and SBTN’s Science-Based Targets for Nature 2.0. (SBTN, 2026; TNFD, 2026a, 2026b). As a species extinction risk measure aligned with the NPI metrics, STAR_T_ is now embedded in the main corporate nature disclosure and target-setting frameworks. This is critical, given the lack of connection in the KMGBF between the target (Target 19) for increasing finance for biodiversity and its Goal (Goal A) for biodiversity outcomes (Mair et al., 2024). In the EU, Corporate Sustainability Reporting Directive (CSRD) requires the largest companies to report against the European Sustainability Reporting Standard on Biodiversity and Ecosystems (ESRS), creating demand for robust species-level metrics.

## Conclusions

Whole-of-society and whole-of-government approaches mean that biodiversity should be mainstreamed into plans, policies and implementation across all sectors by all actors. Our results demonstrate once again that for some actors and sectors the individual and isolated potential to contribute to global targets is large but for most it is a relatively small component of the global total, requiring collective contributions across realms and landscape-wide cross-sectoral collaboration. STAR offers a scalable approach for synthesising a large amount of complex ecological information into meaningful decision support. The realm-integrated estimates presented here unlock the capacity to integrate even further ecological complexity, supporting more rapid and robust decisions to benefit biodiversity.

## Methods

### 1. Species data

The species scope was any animal or plant species from groups for which a comprehensive number (>80% of formally described species) have been assessed on the IUCN Red List of Threatened Species (version 2025-2). IUCN Red List assessments (version 2025-2) and accompanying data were downloaded from the IUCN Red List website (IUCN, 2025c) for amphibian, bird, mammal, reptiles, freshwater fishes, freshwater decapod crustaceans (families: families: Alpheidae, Astacidae, Atyidae, Cambaridae, Desmocarididae, Euryrhynchidae, Gecarcinucidae, Palaemonidae, Parastacidae, Potamidae, Potamonautidae, Pseudothelphusidae, Trichodactylidae, Typhlocarididae and Xiphocarididae), freshwater odonates, trees (growth forms: ‘Tree’ of any size and ‘Succulent - tree’), and any species associated with the marine system. The downloaded data were further refined to taxonomic groups listed as comprehensively assessed according to Red List supplementary table 2a (IUCN, 2025c) and were Near Threatened or threatened (Vulnerable, Endangered, or Critically Endangered). Mangrove and seagrass species were identified from the Red List spatial data classification (IUCN, 2025b), and no further filtering was applied to tree assessments (excluding mangroves), as taxonomic filtering for these groups is not appropriate and not specified in Red List Supplementary Table 2a.

Threat data for all species were filtered following Mair et al. (2021), in which threats were removed if the timing was ‘Past, Unlikely to Return’ and the combination of scope and severity resulted in an expected population decline of zero. Missing or unknown scope and severity were filled following Mair et al. (2021). Species with no threats after filtering were excluded, leaving 16,237 animal and 18,258 plant species (Table S2a and b).

Rather than grouping species by realm, we grouped habitats by realm and allowed species to be associated with multiple realms according to their habitat associations (Supplementary Information). Here we use the term ‘realm’ to refer to the broad biosphere divisions of terrestrial, inland waters and marine following Keith et al. (2022) (termed ‘system’ in The IUCN Red List of Threatened Species). The term ‘inland waters’ was chosen over freshwater as inland waters can also be saline, brackish, or alkaline (Zadereev et al., 2020). Therefore, inland waters here included both inland water bodies and various inland wetland habitat types (Supplementary Information). Inland waters is used rather than inland wetlands to align with the wording used in the KMGBF. Trees (excluding mangroves) were exclusively terrestrial.

### 2. Estimating area of habitat (AOH)

Area of habitat (AOH) is defined as suitable habitat at suitable elevation, or depth (for marine habitats), within the species’ range (Brooks et al., 2019; Turner et al., 2024). AOH for cross-realm species was refined by elevation in inland (terrestrial or inland water) habitat and by depth in marine habitat. Estimating AOH involves first relating non-spatial IUCN habitat classes with land cover classes from appropriate geospatial datasets (Lumbierres et al. 2022a). These relations are combined with species range polygons and the species habitat associations recorded in IUCN Red List assessments to identify suitable habitat within a species range (Lumbierres et al., 2022b). Elevation (or depth) limits recorded in the IUCN Red List assessments are combined with digital elevation models (DEMs (Hawker et al., 2022); or bathymetry spatial data (GEBCO Bathymetric Compilation Group 2025) to further refine suitable habitat to produce estimated AOH (Lumbierres et al. 2022b).

Terrestrial AOH maps for 13,454 trees (excluding mangroves) were accessed from (Salako et al., 2026), in which a translation between IUCN habitats (IUCN, 2012) and Copernicus Global Land cover (Buchhorn et al., 2020) was calibrated using tree observation data, and AOH was mapped within a ‘pseudo-range’ polygon generated from point observations. AOH maps for trees were accessed in the same projection system, at the same resolution, and from the same Red List version as AOH maps generated here for all other included animal and plant species.

For all other animal and plant species, inland AOH and marine AOH were estimated, adjusted and validated independently, then combined into the species’ globally ‘unified AOH’. Inland and marine AOH were mapped independently to facilitate spatial disaggregation and realm-specific adjustments, to offer the best balance between representing the species’ ecology and being generalisable to any Red List evaluated species. As terrestrial and inland water habitats often overlap (e.g. a river running through a forest), these two realms were not disaggregated spatially.

For calculating unified AOH, species’ range polygons were accessed from the IUCN Red List version 2025-2 (IUCN, 2025b), or Birdlife International Handbook of the World (BirdLifeInternational, 2025) for birds. Species were excluded if no relevant range polygons were available. Following Ridley et al. (2026), species’ range polygons were filtered to include areas where the species was recorded as ‘native’, ‘reintroduced’ or ‘assisted colonisation’ in origin, and ‘extant’ or ‘probably extant’ in presence. The presence class ‘probably extant’ is discontinued but still present in older assessments. Only if the species was assessed globally as Critically Endangered with the tags Possibly Extinct or Possibly Extinct in the Wild were range polygons where the species was ‘possibly extinct’ in presence included. Following Ridley et al. (2026) species were excluded if their only available range polygons were ‘generalised’ due to sensitive data or where collection posed a risk to their survival (see IUCN 2024). A total of 15,642 species remained after range polygon filtering and AOH maps were generated for these species (Table S1).

#### 2.1 Translating IUCN Red List habitats into geospatial landcover

For all animals and plants (excluding trees), we constructed a single table relating almost all natural (plus some artificial) habitats in the IUCN Red List habitat classification scheme (IUCN, 2012) with geospatial land or sea cover (Supporting Information), drawing from existing work. Terrestrial habitats (IUCN classes 1 to 4, 6, 8 and 14) were related to geospatial classes from the Copernicus Global Land Service Land Cover dataset (CGLS-LC100, version 3.01, 2019 epoch Buchhorn et al. 2020) following Lumbierres, Dahal, Soria, et al. (2022); Lumbierres, Dahal, Di Marco, et al. (2022a). Marine habitats (classes 9, 10, 11, 12 and 13) were related to the global ecosystems typology indicative spatial layers (GET, v2.1.3, Keith et al., 2023) following Turner et al. (2024) with some adjustments based on advice from the IUCN Red List Unit (Hilton-Taylor pers. comm.). Inland wetland habitats (classes 5.1 to 5.16, excluding 5.8, 5.9, and 5.17) were related to geospatial classes in the Global Lakes and Wetlands Dataset version 2 (GLWDv2; Lehner et al., 2025) by reproducing the analysis of (Ridley et al., 2025) (Supporting Information), in which habitat-wetland cover associations were modelled empirically using species observation data and logistic regression models; a method adapted from (Lumbierres et al. 2022a). To train and test the model, observation data were downloaded from the IUCN Red List (version 2025-2) and supplemented with two distinct GBIF searches, one for inland water-exclusive mammals, birds, amphibians and reptiles (GBIF.org, 2025) and the other for freshwater fishes, odonates, decapod crustaceans and molluscs (GBIF.Org, 2024). Finally, Karst and Other Subterranean Hydrological Systems (class 5.18) were additionally related to the World Karst Aquifer map (WOKAM, Chen et al. 2017), following Ridley et al. (2025).

Following visual examination, three habitat sub-classes that were related to GET in Turner et al. (2024) were here instead related to GLWDv2 classes. These were: Salt Marshes (Emergent Grasses) (habitat class 12.5), Coastal Brackish/Saline Lagoons/Marine Lakes (class 13.4) and Coastal Freshwater Lakes (class 13.5). Additionally, Estuaries (class 9.10) was related to classes in both GET and GLWDv2, which was appropriate in this case only, as neither GLWDv2 or GET captured both the mouth and the head of estuarine rivers.

A total of 233 species (0.8%) were not associated with any habitats that were translated into geospatial land, sea or inland water cover classes. Seven natural habitats were not translated to any land/sea cover classes, along with ‘other’ and ‘unknown’ (classes 17 and 18). These were three inland wetland classes (5.8: Seasonal/intermittent freshwater marshes/pools (under 8 ha), 5.9: Freshwater springs and oases and 5.17: Seasonal saline, brackish or alkaline marshes/pools), Caves and Subterranean (non-aquatic, class 7), three deep benthic subclasses (11.2: Abyssal Plain (4,000-6,000m), 11.3: Abyssal Mountain/Hills (4,000-6,000m) and 11.4: Hadal/Deep Sea Trench (>6,000m)). Five artificial habitats were excluded, including two terrestrial (14.3 Plantations and 14.6 Subtropical/Tropical Heavily Degraded Former Forest) and three aquatic (15.10: Karst and Other Subterranean Hydrological Systems (human-made), 15.5: Excavations (open) and 15.6: Wastewater Treatment Areas). Adjustments to the species AOH were made proactively where they were exclusively associated with these habitats (or non-exclusively in the case of classes 5.8, 5.9, and 5.17).

The CGLS-LC100 data are known to be missing land cover over some island states, territories and islets. We assumed that any grid cell classed as ‘Open Sea’ in CGLS-LC100 that intersected a very small, small, or large island polygon in Global Islands (USGS, ESRI, UNEP-WCMC) vector dataset (Sayre et al., 2019) was missing terrestrial land cover. Such areas were considered suitable for any species associated with terrestrial or inland wetland habitats.

#### 2.2 Input data access and preprocessing

All classes among the land, sea and inland water geospatial datasets were pre-processed to the fraction of each 992.2927 x 992.2927 m cell (hereafter 1 km^2^) covered by that class (in Mollweide Equal Area Projection System). For GLWDv2 and CGLS-LC100 data, this was done following Ridley et al. (2025) and (Ridley et al., 2026). In the GET (version 2.1.3) data (Keith et al. 2023), classes were represented in three levels of occurrence (high, med, low) at 1 km^2^ resolution (WGS84). The data were projected and resampled such that a GET class was considered present in any 1 km^2^ Mollweide cell that overlapped the centroid of any cell in GET where the ecosystem functional group was present at any level.

To allow marine and inland habitat to be combined and avoid overlaps around the coastlines due to differing inputs and raw data resolutions, the marine geospatial inputs were refined by the summed fractional cover of all inland land cover classes. The fractional cover of all inland classes (including all CGLS-LC100 apart from ‘Open Sea’, missing terrestrial land cover, GLWDv2 and WOKAM) was summed and capped at 100%. Where summed fractional cover inland was 0, cells were assumed to be entirely marine. Where summed fractional cover inland was 0-100%, these areas were assumed to be coastal. Thus, the maximum sea cover or marine AOH permitted in any cell was 1 minus the maximum fractional cover of inland cover classes. Inland classes took precedent as CGLS-LC100 and GLWDv2 have higher spatial precision and accuracy, versus GET, which is an indication of the presence of ecosystem functional groups and is not intended for fine-scale decision-making (Keith et al., 2023).

#### 2.3 Proactive and reactive adjustments to AOH

Adjustments to species’ inland AOH were applied where either species were associated with excluded habitat or no (or low for marine; see below) true AOH was identified. Adjustments were applied proactively if a species belonged to a freshwater group (freshwater fishes, decapod crustaceans or odonates) and was associated with any of the excluded inland wetland habitats (habitat classes 5.8, 5.9 or 5.17), because these habitats are difficult to predict geographically and can be associated with a variety of wetland or terrestrial land cover classes (Butterworth, Benbow, & Barton, 2023). Therefore, refining to suitable land cover for these species is associated with a higher risk of omission errors. Proactive adjustments were also applied to species not associated with any mapped habitats in the realm being considered (marine or inland). In both cases, AOH was adjusted to suitable elevation/depth within the realm-specific range where some suitable elevation/depth within the realm-specific range was identified, otherwise the whole realm-specific range was considered potentially suitable. AOH was further adjusted reactively if no true inland AOH was identified or if marine AOH covered less than 5% of the species’ marine range. Adjustments were applied to each realm independently, so that if no marine AOH was identified but inland AOH was, the marine AOH could be adjusted without affecting the inland AOH (and vice versa). In both realms, if suitable habitat within the range was above the threshold (i.e >0 for inland and >5% range for marine) but suitable depth/elevation was not, then AOH represented suitable habitat within the range only, and vice versa. If neither condition was met, the whole realm-specific range was considered potentially suitable, including cases a) where neither suitable habitat and suitable depth/elevation exceeded the threshold or b) where both met the threshold but the overlapping area did not meet the threshold. These AOH adjustments follow (Ridley et al., 2026, 2025; Turner et al., 2024).

Adjustments to species’ inland AOH were applied to 961 species (7% of all species with some inland AOH). For, 644 species the adjustment was applied proactively as the species was a freshwater group and associated with at least one ‘excluded’ freshwater habitat.

Adjustments to species’ marine AOH were applied to 184 species (12% of all species with some marine AOH). Of these, 3 species were not associated with any habitats mapped under the marine approach and adjustments were applied proactively.

#### 2.4 Inland and marine AOH validation

AOH validation was used to identify and iteratively fix systematic errors in the AOH mapping method, following the two-step protocol of Dahal, Lumbierres, Butchart, Donald, & Rondinini (2022), as is standard practice when calculating AOH (Lumbierres et al. 2022b; Ridley et al., 2026, 2025). First, outliers were detected based on the difference between observed AOH prevalence (the proportion of a species’ range that was AOH) and AOH predicted using logistic regression models. Second, point prevalence (the proportion of species’ point observations located where AOH was present) was compared with AOH prevalence to assess whether AOH map performance for the species was better or worse than expected if AOH were distributed randomly. In the first step, inland and marine AOH were validated independently as the logistic regression model required different realm-specific inputs, namely depth and elevation limits. AOH prevalence was predicted as a function of elevation/depth range, elevation/depth mid-point, number of mapped habitats (i.e those translated to mappable land/sea/wetland cover), and realm (i.e Terrestrial-exclusive, Terrestrial-Marine, etc..) with a random effect of family nested within class. In part 2, point prevalence was assessed across each species’ unified AOH. For estimating point prevalence, species observation points from the IUCN Red List were supplemented with two further GBIF searches, one for mammals and birds, and another for any other included species not included in previous searches (GBIF.org User, 2026a, 2026b). All species observations used to calibrate habitat-land cover translation tables were excluded from final AOH validation. Any systematic errors identified were corrected iteratively and AOH maps regenerated. As points were randomly sampled to leave one distinct point per 1 x 1 km cell, point prevalence can also be interpreted as the proportion of cells where the species has been observed, where AOH was estimated to be present. AOH maps for trees (excluding mangroves) were validated by Salako et al. (2026) following a similar approach.

Among the 13,454 species (excluding trees) for which the final inland AOH represented True inland AOH, the mean inland AOH prevalence was 0.47 (SD 0.35). The difference between observed inland AOH prevalence and inland AOH prevalence predicted by the logistic regression model identified 350 species to be outliers.

Among the 1,410 species for which the final marine AOH represented True marine AOH, the mean marine AOH prevalence was 0.57 (SD 0.36). The difference between observed marine AOH prevalence and marine AOH prevalence predicted by the logistic regression model identified 71 species to be outliers.

A total of 1,182 species had a unified AOH map generated and were observed in at least 10 distinct cells, thus used in point validation. Point prevalence ranged from 0 to 1 with a mean of 0.95 (SD 0.13). A total of 1,132 species (95.8 %) had a global AOH map that performed better than expected if AOH were distributed within the range at random. The remaining 50 species had a lower point prevalence than AOH prevalence.

#### 2.5 Criteria for including marine and inland AOH in unified AOH

Inland AOH was generated for all amphibians, birds, mammals, reptiles, freshwater groups (decapod crustaceans, odonates and fishes), mangroves and seagrasses. Marine AOH was generated for all birds, mammals, cephalopods, lobsters, reef-building corals, reptiles, marine fishes, mangroves and seagrasses.

For species exclusively associated with the marine system according to its IUCN Red List assessment, unified AOH consisted of marine AOH only. Likewise, for species exclusively associated with terrestrial or freshwater systems, unified AOH represented inland AOH only. If a species was associated with terrestrial or freshwater systems but was not associated with any mapped inland habitat classes then the entire inland range was considered potentially suitable. The exception to this was where a species was associated with terrestrial or freshwater systems but its IUCN Red List assessment only reported associations with non-estuarine neritic, pelagic or deep ocean habitats (habitat classes 9 [except 9.10], 10 and 11). The unified AOH for such species represented the marine AOH only (i.e. the inland AOH was excluded). Because habitat classes 12.5, 13.4 and 13.5 (in traditionally marine supraclasses) were translated to GLWDv2 classes, if a species was associated with the marine system but was not associated with any mapped marine habitats then marine AOH was excluded from the unified AOH. The only exception was where habitat associations for the species were missing or unknown, in which case marine AOH was included in unified AOH, representing either the whole marine range or suitable depth within the marine range where identifiable.

A total of three species were excluded as they were exclusively associated with the marine system and the three habitats from traditionally marine supraclasses that here were translated to GLWDv2. Further, one odonate (*Orthetrum poecilops*) fit the criteria to have marine AOH included in its unified AOH but four of the five habitats were translated to inland land cover classes and its range polygon was positioned in inland coastal areas. Therefore, excluding marine AOH for this species did not impact the unified AOH. A marine AOH map was generated for all other species that fit the criteria to include the marine component in unified AOH.

### 3. Calculating STAR_T_

We calculated the threat abatement component (STAR_T_) of the STAR metric at the level of a given threat (*t*) to a given species (*s*) in a given location (*i*) following Mair et al. (2021) as follows:

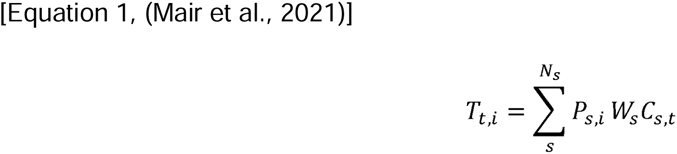

A species’ total global STAR_T_ score, *W_s_*, was an ordinal weighting based on its IUCN Red List extinction risk category (Near Threatened [NT] = 100, Vulnerable [VU] = 200, Endangered [EN] = 300, Critically Endangered [CR] = 400). The proportional contribution of each threat (*C_s,t_*) was calculated as the expected population decline in species *s* resulting from threat t as a proportion of the total expected population decline across all threats to species *s*. Expected population decline was derived from the combination of scope and severity reported for each threat in the species’ IUCN Red List assessment following Garnett et al. (2019). The proportional contribution of each location (*P_s,i_*) was calculated as the suitable habitat for the species at the location as a proportion of the species’ total global AOH.

STAR_T_ was estimated across all 29,083 included species, both globally, where each location (*i*) was a 1 km^2^ cell (in Mollweide Equal Area projection system), and for each country or territory in the Global Administrative Areas dataset (GADM, version 4.1)(GADM, 2018) for inland and EEZ (World EEZ v12, Flanders Marine Institute (VLIZ), Belgium 2023) for marine. To calculate the total country-level STAR_T_, country polygons (GADM and EEZs) were re-projected to Mollweide Equal Area projection system and STAR_T_ summed within all cells whose centroid fell within the country polygon was calculated. GADM boundaries were used to summarise country-level contribution to inland opportunity and EEZs used to assess country-level contributions to marine opportunity. To calculate STAR_T_ per threat or realm per country, Eqn 1 was applied where *P_s,i_* was the proportion of each species’ unified AOH represented in cells whose centroid fell within the country polygon, and summed across species in the threat or realm group.

### 4. Principal components analysis of geographic threat complexes

Principal components analysis (PCA) was used to assess dominant patterns of geospatial covariation among threats. The PCA model was fitted using the percent contribution of each threat across a sample of 100,000 points, randomly distributed across marine and inland areas, and the prcomp function in R programming language (R Core Team, 2026). Variables were zero-centred before analysis. Principal components (threat complexes) were interpreted according to the proportion of total variance explained and the contribution (i.e. loadings) that each threat made to the principal components. Contributions of the principal components were then predicted for each 1 x 1 km cell globally based on the percent contribution of each threat in each cell.

## Declarations

## Data availability statement

Raw Data inputs are available from the external datasets cited in the main text. Pre-processed inputs for AOH mapping are available here (https://doi.org/10.5281/ZENODO.19220101). Final datasets supporting the results presented here are available in supplementary information. For non-commercial purposes, the output data will be available via the IUCN Red List website. For commercial purposes, all output data must be accessed via the Integrated Biodiversity Assessment Tool (https://www.ibat-alliance.org/).

## Code availability statement

Code to reproduce unified AOH generation and calculate STAR_T_ using a sample of input data is available here: https://github.com/FA-Ridley/UnifiedAOH_STAR_Pipeline.

## Acknowledgements

We acknowledge the vast number of Red List Assessors and IUCN staff for their contributions to the IUCN Red List assessments and coordination required for this work, particularly C. Polllock and R. Jenkins. We acknowledge additional contributions to the conceptual and methodological development of AOH and STAR_T_ for plants by S. Bachman, and to the development of crucial input datasets and methods for AOH and STAR_T_ for inland wetland species by B. Lehner, I. Harrison, N. Cumberlidge and V. Clausnitzer.

## Author contributions

FAR contributed to the methodology, formal analysis, validation, investigation, data curation, visualisation and writing the original draft. LM contributed to the methodology and supervision. BRG contributed to methodology, formal analysis and visualisation. LB, TB, SHMB, MWD, FH, BRG, RJ, NM, PJKM, TS, ST, and JT contributed to methodology, analysis, and validation. DB, MBo, MBr, FC, ND, EF, EF-C, RG, RH, CH-T, MH, ML, RJ, SP, MR, AR, OS, CS, MS, BS, AV and TW contributed to stakeholder insights, data curation, resources, writing review and editing. AR, TS, NM, TB, LM and PJKM contributed to funding acquisition and project administration. All authors contributed to conceptualisation, writing review and editing.

## Extended Data

### Tables

**Table S1.**
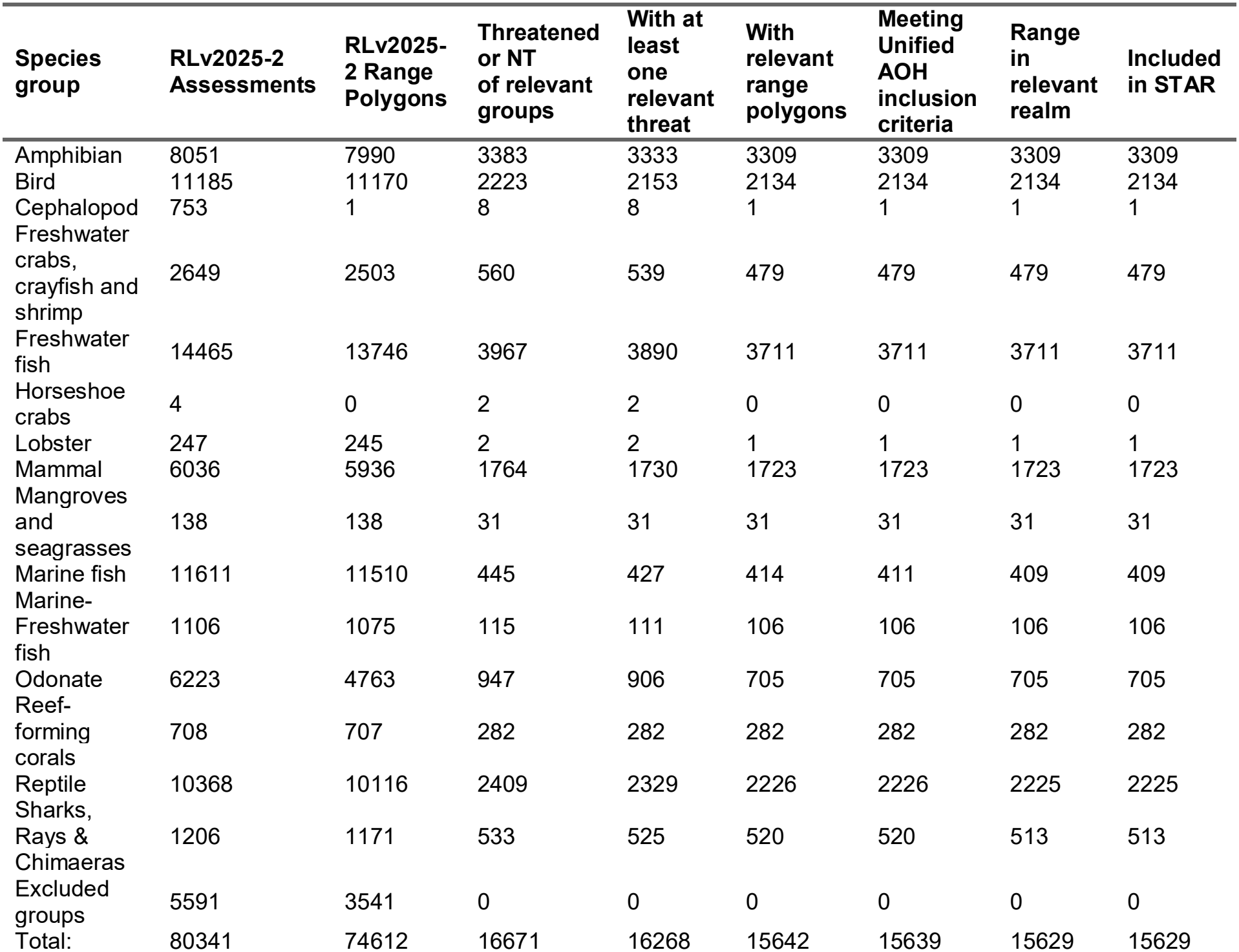
The number of species included at each stage of species data filtering by species group.

| **Species group** | **RLv2025-2 Assessments** | **RLv2025-2 Range Polygons** | **Threatened or NT of relevant groups** | **With at least one relevant threat** | **With relevant range polygons** | **Meeting Unified AOH inclusion criteria** | **Range in relevant realm** | **Included in STAR** |
|---|---|---|---|---|---|---|---|---|
| Amphibian | 8051 | 7990 | 3383 | 3333 | 3309 | 3309 | 3309 | 3309 |
| Bird | 11185 | 11170 | 2223 | 2153 | 2134 | 2134 | 2134 | 2134 |
| Cephalopod | 753 | 1 | 8 | 8 | 1 | 1 | 1 | 1 |
| Freshwater crabs, crayfish and shrimp | 2649 | 2503 | 560 | 539 | 479 | 479 | 479 | 479 |
| Freshwater fish | 14465 | 13746 | 3967 | 3890 | 3711 | 3711 | 3711 | 3711 |
| Horseshoe crabs | 4 | 0 | 2 | 2 | 0 | 0 | 0 | 0 |
| Lobster | 247 | 245 | 2 | 2 | 1 | 1 | 1 | 1 |
| Mammal | 6036 | 5936 | 1764 | 1730 | 1723 | 1723 | 1723 | 1723 |
| Mangroves and seagrasses | 138 | 138 | 31 | 31 | 31 | 31 | 31 | 31 |
| Marine fish | 11611 | 11510 | 445 | 427 | 414 | 411 | 409 | 409 |
| Marine-Freshwater fish | 1106 | 1075 | 115 | 111 | 106 | 106 | 106 | 106 |
| Odonate | 6223 | 4763 | 947 | 906 | 705 | 705 | 705 | 705 |
| Reef-forming corals | 708 | 707 | 282 | 282 | 282 | 282 | 282 | 282 |
| Reptile | 10368 | 10116 | 2409 | 2329 | 2226 | 2226 | 2225 | 2225 |
| Sharks, Rays & Chimaeras | 1206 | 1171 | 533 | 525 | 520 | 520 | 513 | 513 |
| Excluded groups | 5591 | 3541 | 0 | 0 | 0 | 0 | 0 | 0 |
| Total: | 80341 | 74612 | 16671 | 16268 | 15642 | 15639 | 15629 | 15629 |

**Table S1b.** The number of trees included at each stage and final total of included species.

| **Species group** | **RLv2025-2 Assessments** | **RLv2025-2 Range Polygons** | **Threatened or NT of relevant groups** | **With at least one relevant threat** | **With spatial data** | **Meeting Unified AOH inclusion criteria** | **Range in relevant realm** | **Included in STAR** |
|---|---|---|---|---|---|---|---|---|
| *Trees (non-mangrove) | 19811 |  | 19811 | 18227 | 13810 |  |  | 13454 |
| Other included Groups | 74750 | 71071 | 16671 | 16268 | 15642 | 15639 | 15629 | 15629 |
| Total: | 94561 |  | 36482 | 34495 | 29452 |  |  | 29083 |

\*For non-mangrove tree 'with spatial data' represents the number of species with AOH maps generated by Salako et al. (2026). Species included in STAR<sub>T</sub> represent species with at least one relevant threat that also had an AOH map.

**Table S2.** The number of species of each extinction risk category in each group included in estimating STAR_T_.

| Species group | Near Threatened | Vulnerable | Endangered | Critically Endangered |
|---|---|---|---|---|
| Amphibian | 411 | 806 | 1,288 | 804 |
| Bird | 921 | 649 | 361 | 203 |
| Freshwater crabs, crayfish and shrimp | 58 | 216 | 116 | 89 |
| Freshwater fish | 709 | 1,153 | 1,176 | 673 |
| Mammal | 386 | 553 | 554 | 230 |
| Mangroves and seagrasses | 12 | 11 | 6 | 2 |
| Marine fish | 93 | 206 | 89 | 21 |
| Marine-Freshwater fish | 30 | 33 | 24 | 19 |
| Odonate | 148 | 248 | 236 | 73 |
| Reef-forming corals | 13 | 43 | 197 | 29 |
| Reptile | 508 | 570 | 753 | 394 |
| Sharks, Rays & Chimaeras | 121 | 184 | 120 | 88 |
| Trees | 2,040 | 4,064 | 5,356 | 1,994 |
| Cephalopod | 1 | 0 | 0 | 0 |
| Lobster | 1 | 0 | 0 | 0 |
| Total: | 5,452 | 8,736 | 10,276 | 4,619 |

**Table S3.**
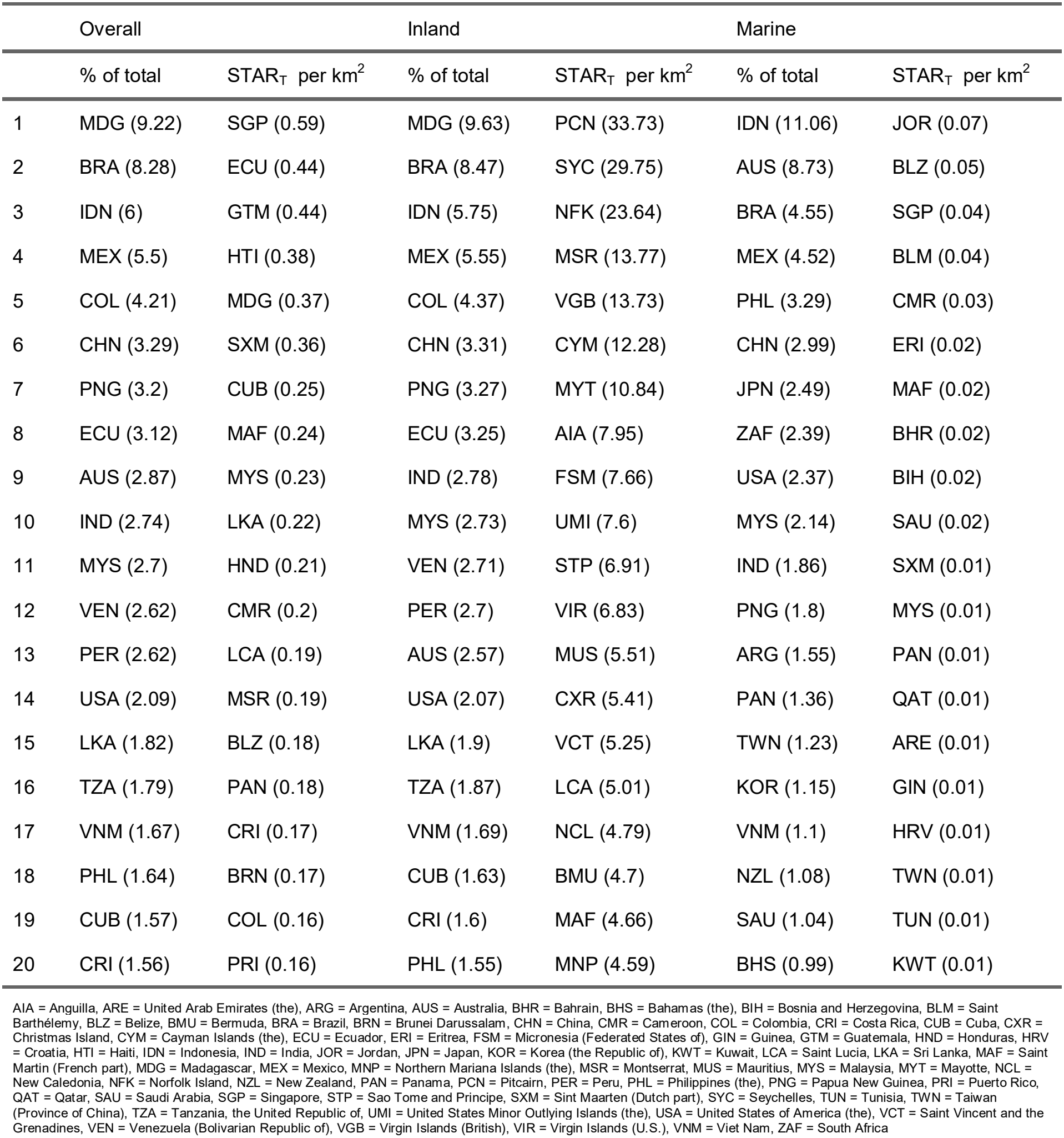
Ranking of countries in terms of their contributions to marine, inland and overall opportunity to reduce extinction risk for animals and plants.

**Table S4.** Summary of total STAR_T_, number of species and STAR_T_ per species for each habitat realm. T = Terrestrial, M = Marine, F = Inland Waters.

| Habitatrealm | STAR | n.sp | PercentSpecies | PercentSTAR |
|---|---|---|---|---|
| ExcludedUnknownOther | 67,700 | 233 | 0.8011553 | 0.9373096 |
| F | 1,056,300 | 4,284 | 14.7302548 | 14.6245223 |
| F-M | 95,100 | 412 | 1.4166351 | 1.3166639 |
| F-M-T | 23,200 | 111 | 0.3816663 | 0.3212051 |
| F-T | 704,600 | 2,777 | 9.5485335 | 9.7552196 |
| M | 252,900 | 1,071 | 3.6825637 | 3.5014122 |
| M-T | 51,000 | 218 | 0.7495788 | 0.7060974 |
| T | 4,972,000 | 19,977 | 68.6896125 | 68.8375699 |

### Figures

**Figure S1.**
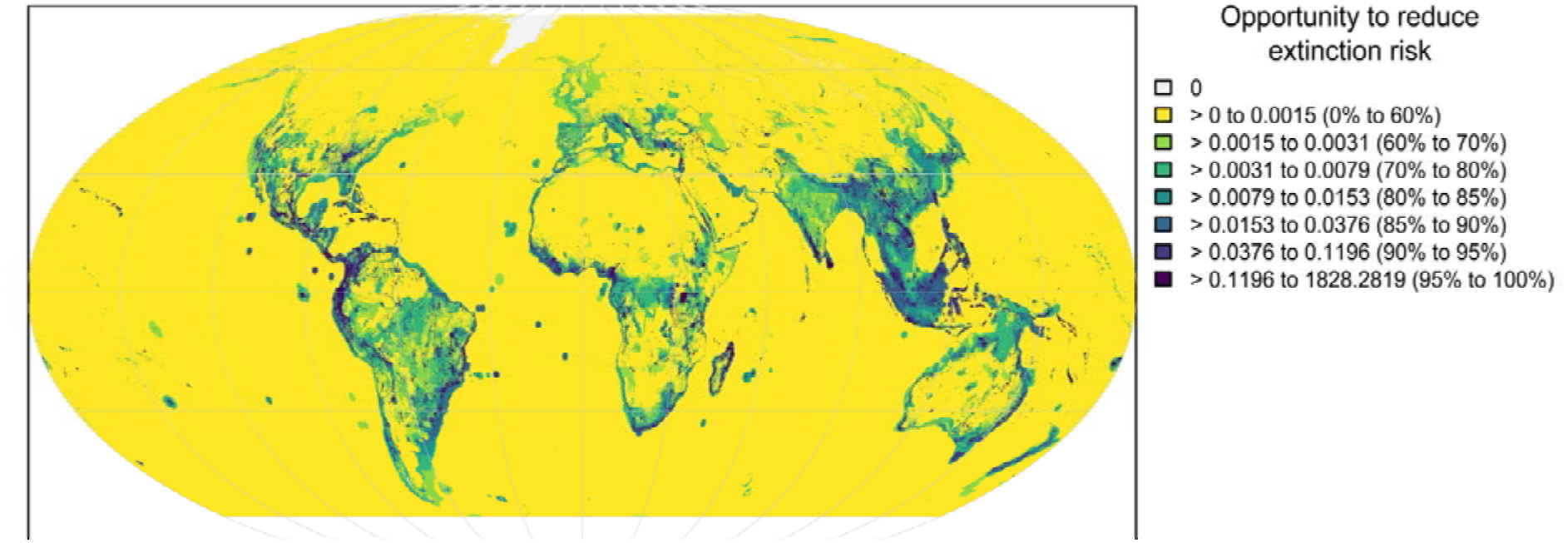
Total opportunity to reduce extinction risk via abating threats (STAR_T_) for inland and marine fauna per 1 x 1 km cell.

**Figure S2.**
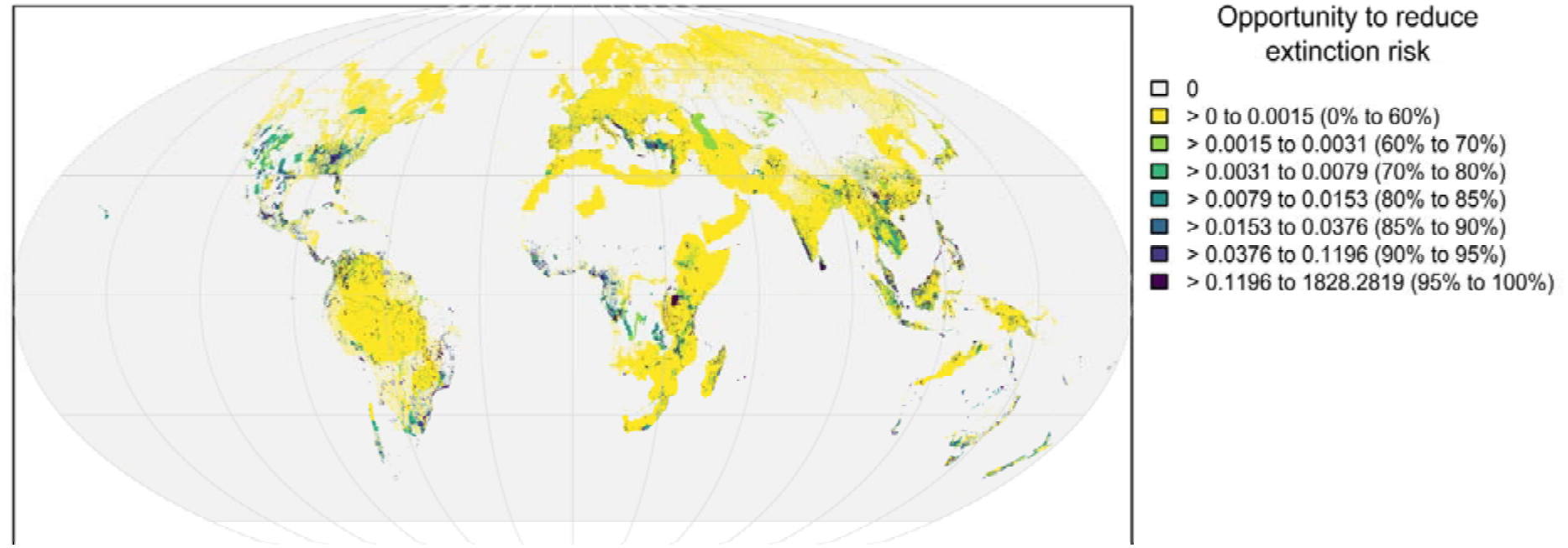
Total opportunity to reduce extinction risk via abating threats (STAR_T_) for freshwater fishes, decapod crustacean, and odonates, per 1 x km cell.

**Figure S3** Maximum opportunity to reduce extinction risk for fauna and flora (STAR_T_), via abating particular threats per 25 x 25 km cell.

**Figure S4.**
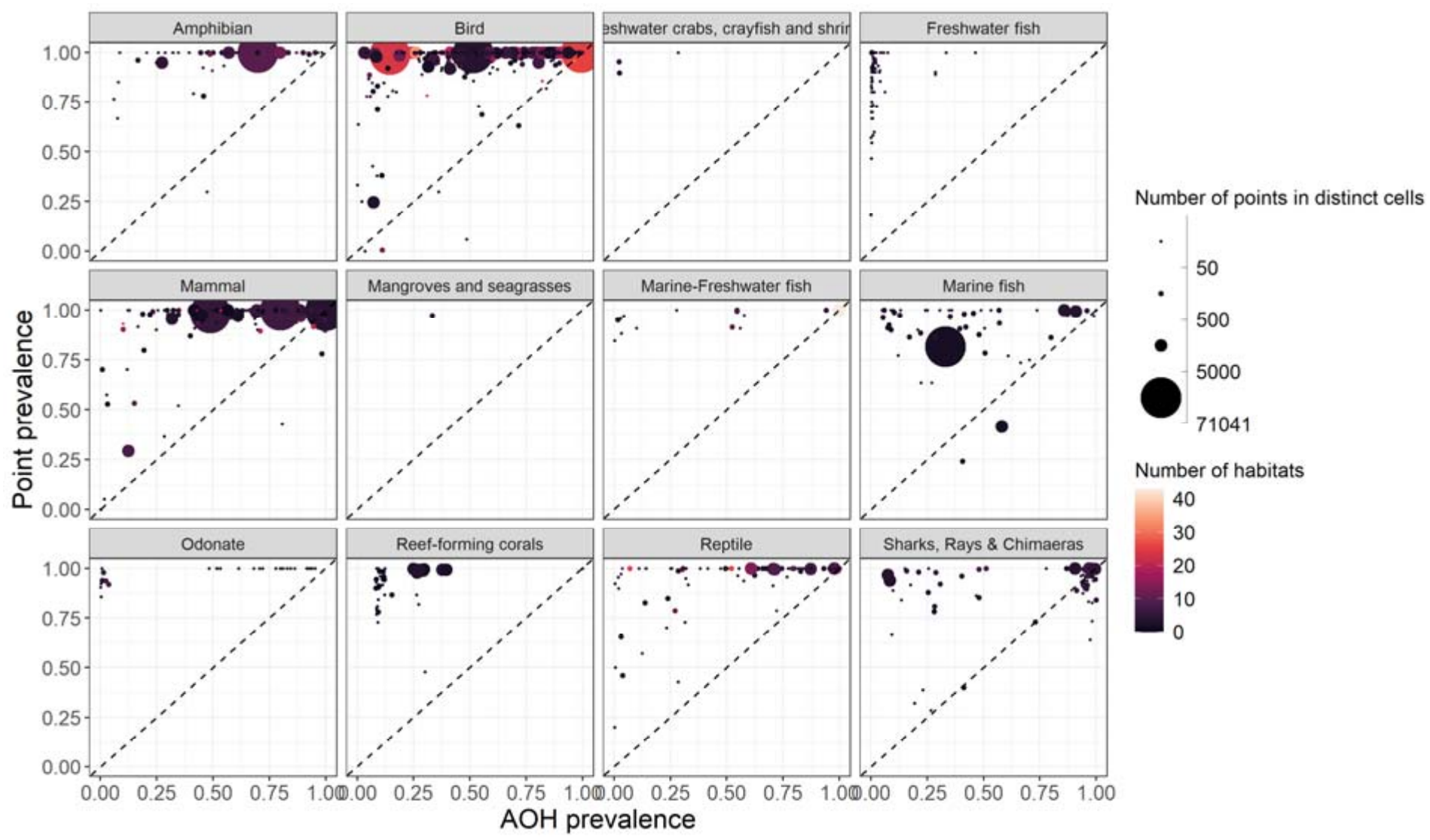
The relationship between point prevalence (proportion of species observations where AOH was present) and AOH prevalence (the proportion of a species’ range where AOH was present) for each species group

## Supplementary Information

**Supplementary File 1. Large Supplementary Tables**

